# Confined coacervation redistributes mechanical dissipation across timescales in elastin-like recombinamer hydrogels

**DOI:** 10.64898/2026.12.15.774219

**Authors:** Sheila Lorenzo, Sergio Acosta, Luis Quintanilla-Sierra, Matilde Alonso, José Carlos Rodríguez-Cabello

## Abstract

Cells sense and respond to changes in the viscoelastic properties of their extracellular matrix, thus influencing complex processes such as tumor cell invasion or stem cell differentiation. Investigating these responses requires biomaterial platforms with precisely tunable viscoelastic properties. Here, protein condensates are introduced as a means of regulating matrix viscoelasticity. A thermoresponsive elastin-like recombinamer (ELR) that forms condensates in aqueous solution at physiological temperature is incorporated into an RGD-bearing covalent ELR hydrogel. At physiological temperature, increasing its loading raises the shear loss modulus at 5 Hz by up to 16-fold, while the storage modulus remains broadly comparable. Condensate incorporation also increases stress retention under sustained deformation. These changes in matrix viscoelasticity are accompanied by changes in cell morphology. Human fibroblasts cultured on the hydrogel surface tend to show reduced spreading and more rounded morphologies at higher condensate loadings. This strategy establishes protein condensation as a design principle for engineering multiphase matrices with tailored viscoelastic responses, expanding the material design space for mechanobiology, tissue engineering, and regenerative medicine.

## 1. Introduction

The extracellular matrix (ECM) provides a dynamic microenvironment in which biochemical, structural, and mechanical cues collectively regulate cell behavior and tissue organization. Through integrin-mediated adhesions and actomyosin-generated forces, cells continuously probe their surroundings and translate mechanical signals into responses that govern adhesion, migration, proliferation, and differentiation.^[1,2]^ Importantly, the mechanical behavior of soft tissues is not purely elastic but exhibits pronounced time dependence, including stress relaxation, creep, and viscous energy dissipation.^[3,4]^ Consequently, cellular responses depend not only on matrix stiffness but also on how mechanical stresses are transmitted, redistributed, and dissipated over time.^[5–8]^ Alterations in ECM viscoelasticity have also been associated with pathological states, including fibrosis and tumor progression.^[9–11]^ Developing biomaterials that reproduce and independently modulate these mechanical features is therefore critical for understanding cell–matrix interactions and engineering instructive microenvironments for tissue regeneration and disease modeling.

Hydrogels based on natural polymers, including alginate and hyaluronic acid, and synthetic polymers such as poly(ethylene glycol) and polyacrylamide have provided versatile platforms for investigating how matrix mechanics regulate cellular responses.^[12–15]^ Strategies involving reversible ionic interactions, supramolecular associations, and dynamic covalent bonds have enabled control over stress-relaxation behavior, while the incorporation of mobile or physically entrapped polymer components offers alternative routes to modulate viscous dissipation.^[15,16]^ Despite these advances, modulation of time-dependent mechanical properties often involves changes in crosslinking chemistry, bond-exchange kinetics, or polymer network architecture. Such modifications may simultaneously affect swelling, mesh size, and the presentation or accessibility of adhesive ligands, complicating the interpretation of cell-material interactions.^[17–20]^ Moreover, the accessible mechanical responses remain constrained by the specific molecular relaxation mechanisms incorporated into the network.^[12,14–16,21]^ These limitations motivate alternative strategies in which the time-dependent mechanical response can be adjusted through additional material components while retaining the underlying chemistry of the structural network.

One promising approach is to integrate physically dynamic phases within covalently crosslinked hydrogels, creating heterogeneous matrices in which the structural network and secondary molecular assemblies contribute differently to the overall mechanical response.^[16]^ Biomolecular condensates are particularly attractive in this context. Formed through phase separation driven by multivalent, noncovalent interactions, these membrane-less assemblies exhibit diverse internal organizations and material properties.^[22–24]^ While condensates have been extensively investigated for their biological roles in molecular compartmentalization and the regulation of biochemical reactions, engineered condensates have also emerged as functional materials capable of concentrating biomolecules and organizing enzymatic processes.^[22,23]^ Importantly, their inherent mechanical dynamics provide an additional opportunity: exploiting protein condensates as tunable components of heterogeneous soft materials.

The viscoelastic properties of protein condensates are governed by transient molecular associations, chain dynamics, and the collective organization of proteins within the condensed phase.^[24]^ The strength and lifetime of these interactions influence the balance between elastic and viscous responses, as well as the characteristic timescales of molecular rearrangement. Accordingly, condensate composition, sequence architecture, and intermolecular interactions can be engineered to modulate viscosity, viscoelasticity, and relaxation dynamics.^[25,26]^ Incorporating such assemblies into a covalent crosslinked hydrogel could therefore provide a means of modifying its macroscopic time-dependent response without relying exclusively on changes to the crosslinked network. However, how protein condensation and the resulting phase organization influence the macroscopic mechanical response of an embedding hydrogel remains poorly understood. Addressing this question could establish protein condensation as a molecular design strategy for engineering bioactive matrices with tunable viscoelastic properties.

Intrinsically disordered protein polymers (IDPPs) offer a versatile molecular platform for integrating these functions. Among them, elastin-like recombinamers (ELRs), inspired by the repetitive domains of natural elastin, combine thermoresponsive behavior with genetically encoded bioactive sequences.^[27]^ Their chemical functionalization with complementary azide and strained-alkyne groups enables the formation of covalent hydrogels through strain-promoted azide-alkyne cycloaddition (SPAAC), under mild conditions without the need for metal catalysts or irradiation.^[28,29]^ Injectable ELR formulations can thus assemble in situ to provide structural support, present adhesion sites, and permit cell-mediated remodeling.^[30,31]^ Beyond their use as structural matrices, ELRs can be engineered to undergo controlled phase separation and form condensates with tunable composition and internal organization.^[32]^ Variations in sequence composition, chain architecture, and charge distribution have been shown to regulate condensate formation, miscibility, and multiphase organization.^[33,34]^ Such condensates can also modulate enzyme reaction kinetics, selectively recruit target molecules, and establish distinct ionic microenvironments.^[35–37]^ The ability to engineer both covalent bioactive networks and dynamic condensed phases within the same recombinant protein family provides a particularly attractive foundation for developing hydrogels in which mechanical properties can be regulated through protein phase behavior.

Here, we develop a protein-based hydrogel platform that integrates thermoresponsive ELR condensates within a bioactive, SPAAC-crosslinked ELR network to investigate the contribution of protein phase separation to matrix viscoelasticity. By systematically varying the concentration of the covalent network and the loading of condensate-forming proteins, we examine how these two components govern elastic resistance, viscous dissipation, and stress relaxation. Rheological characterization below and above the thermal transition reveals that the incorporation of condensate-forming ELRs can enhance oscillatory dissipation while largely preserving the elastic modulus and, under selected conditions, increase stress retention during sustained deformation. We further investigate the morphological responses of human fibroblasts to assess the cellular response to these heterogeneous matrices. Together, these findings establish protein condensation as a molecularly programmable strategy for expanding the viscoelastic properties accessible to bioactive hydrogels through the integration of dynamic protein-rich phases within covalent networks.

## 2. Results and Discussion

### 2.1. Protein condensation enables time-dependent mechanical modulation in covalent hydrogels

We designed a two-component hydrogel comprising a covalently crosslinked ELR network (N-ELR) and a thermoresponsive, condensate-forming component (C-ELR) (**Figure 1A, B**). For the continuous network, we selected a previously established ELR hydrogel with well-characterized mechanical properties and demonstrated capacity to support cell infiltration and extracellular matrix deposition.^[29,38,39]^ The network combines a structural ELR and a second ELR bearing genetically encoded RGD adhesion motifs.^[40]^ Functionalization with complementary bicyclononyne and azide groups enables covalent ‘click’ network formation through SPAAC, providing a structural stable and bioactive elastic framework (**Figure 1A, S1, S2, S3** and **Table S1**).

To introduce a phase-separating component, we built on our previous work demonstrating that the architecture of oppositely charged ELR blocks regulates condensate miscibility and enables the coexistence of compositionally distinct protein-rich phases.^[34]^ Here, we engineered an isoleucine-based analog with a reduced transition temperature (*T*_t_; 27.7 ± 0.2 °C in ultrapure water and 29.2 ± 0.4 °C in DPBS), promoting phase separation at physiological temperature (**Figure 1B, Table S1, and Figure S3**). In solution, this protein also exhibited the ability to form compositionally distinct domains when combined with a noncharged ELR (**Figure S4**). Following incorporation into the covalent hydrogel, fluorescence imaging revealed weak spatial intensity correlations and asymmetric overlap between the C-ELR and the ELR network, consistent with a heterogeneous protein distribution rather than uniform colocalization (**Figure S5**). Although these observations are consistent with spatial segregation of the protein components within the hydrogel, the topology, connectivity, and molecular dynamics of the C-ELR-rich domains remain to be established.

We next examined whether the incorporation of C-ELR altered the mechanical response of the hydrogel. At 4°C, below the *T*_t_ of the protein components, hydrogels with and without the C-ELR exhibited broadly similar oscillatory responses (**Figure 1E**). In contrast, at 37 °C, where C-ELR undergoes phase separation in solution, its incorporation produced a marked increase in the shear loss modulus (*G”*), while the shear storage modulus (*G’*) remained largely comparable to that of the C-ELR-free network (**Figure 1F**).

We then investigated whether the enhanced oscillatory dissipation was accompanied by changes in stress relaxation under sustained deformation. Notably, despite exhibiting higher *G”*, C-ELR-containing hydrogels retained a greater fraction of the applied stress during sustained deformation at 37 °C (**Figure 1G**).

**Figure 1.**
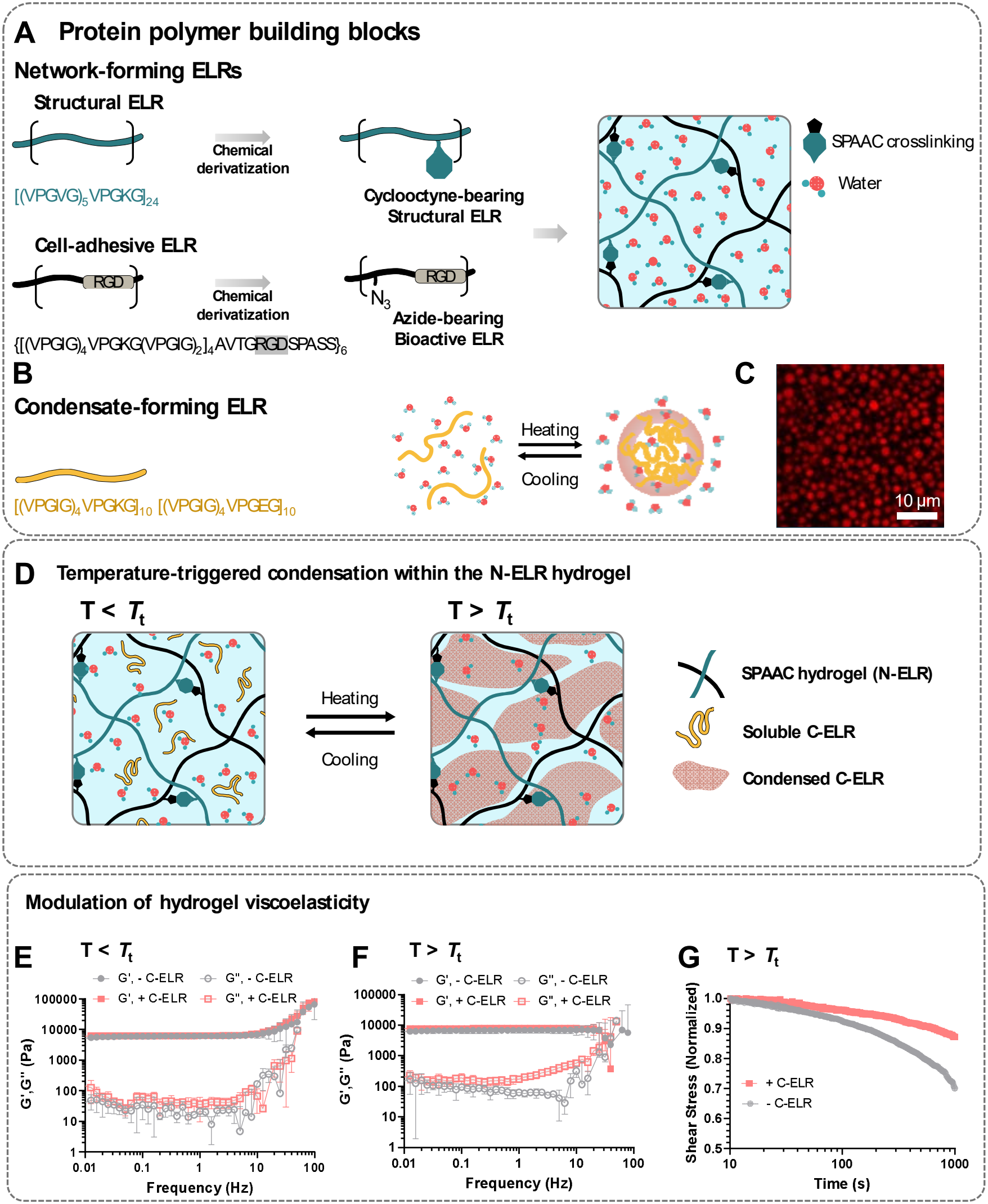
Design and mechanical response of ELR hydrogels containing a condensate-forming protein. (A) Schematic representation of the network-forming elastin-like recombinamers (N-ELRs), their functionalization with cyclooctyne and azide groups, for subsequent covalent hydrogel formation through strain-promoted azide-alkyne cycloaddition (SPAAC). An RGD-bearing ELR provides cell-adhesion motifs within the network. (B) Scheme of the thermoresponsive liquid-liquid phase separation (LLPS) of the charged ELR diblock in solution, forming a protein-rich condensed phase coexisting with a dilute aqueous phase above its transition temperature, *T*_t_. (C) Representative confocal fluorescence image of diblock condensates in solution at 37 °C. (D) Conceptual representation of the covalent hydrogel containing soluble diblock below *T*_t_ and a confined protein-rich condensed phase (C-ELR) above *T*_t_. (E, F) Frequency dependence of the storage modulus, *G*′, and loss modulus, *G”*, of N-ELR hydrogels without (-C-ELR) and with (+C-ELR) the condensate-forming ELR, measured at (E) 4 °C and (F) 37 °C. (G) Stress-relaxation behavior of -C-ELR and +C-ELR hydrogels at 37 °C, showing increased stress retention upon C-ELR incorporation. For panels E-G, hydrogels contained 10% (w/v) N-ELR, with or without 5% (w/v) C-ELR, corresponding to a C-ELR-to-N-ELR mass ratio (*r*_C/N_) of 0.50 in the +C-ELR formulation.

### 2.2. Condensate-forming protein content tunes oscillatory dissipation in ELR hydrogels

To determine whether the enhanced oscillatory dissipation and stress retention observed upon C-ELR incorporation could be systematically controlled, we investigated the combined effects of covalent network concentration and condensate loading. Hydrogels were prepared with N-ELR concentrations of 7.5, 10, and 15% (w/v) and the relative C-ELR-to-N-ELR mass ratio, (*r*_C/N_) of 0, 0.25, 0.50, and 0.75, to examine the viscoelastic contribution of the added protein polymer in its dissolved and condensed states (**Figure 2A**). These ratios refer to the nominal composition at preparation (**Table S2**), with C-ELR physically entrapped within the covalent N-ELR network.

At 4 °C, below the thermal transitions identified for the protein components in solution (**Figure S3**), all hydrogels exhibited predominantly elastic behavior, with *G’* substantially exceeding *G”* and showing limited frequency dependence over 0.01–10 Hz (**Figures S7**). Increasing the N-ELR concentration increased *G’*, whereas C-ELR loading produced smaller, nonmonotonic changes within each network concentration (**Figure S8**), consistent with the covalent network providing the principal contribution to elastic storage.^[41,42]^ Nevertheless, the dissolved protein component was not mechanically inactive. While C-ELR loading produced no systematic increase in *G”* or phase angle (δ) in 7.5% N-ELR hydrogels, both parameters increased over portions of the frequency range in the 10 and 15% networks (**Figures S7, S8**). This behavior suggests that dissolved C-ELR chains can contribute to mechanical dissipation even in the absence of macroscopic phase separation. Similar effects have been described in covalently crosslinked hydrogels containing mobile or physically entrapped polymer chains, where additional molecular rearrangements and frictional interactions can increase viscous losses without proportionately increasing elastic storage.^[15,43]^

At 37 °C, under conditions favoring C-ELR condensation, the influence of protein polymer loading became substantially more pronounced across all the three N-ELR concentrations (**Figure 2B-D**). The loss modulus exhibited relatively weak frequency dependence at low frequencies (approximately 0.01-0.3 Hz), followed by a stronger increase at higher frequencies, particularly in C-ELR-containing formulations. To minimize potential contributions from instrumental inertia and other high-frequency measurement effects,^[44]^ quantitative analyses were restricted to 0.01-6 Hz.

At 5 Hz, increasing *r*_C/N_ from 0 to 0.75 raised *G”* from 65.6 ± 33.4 to 743.8 ± 331.7 Pa in the 7.5% N-ELR network, from 41.3 ± 33.9 to 676.3 ± 63.6 Pa in the 10% network, and from 346.5 ± 201.8 to 1356.6 ± 661.9 Pa in the 15% network (**Figure 2F**). These values represent approximately 11.3-, 16.4-, and 3.9-fold increases in the mean *G”*, respectively, while *G’* remained comparable within each network series (**Figure 2E**). This shift in mechanical behavior was also reflected in the phase angle (**Figure S9**). In hydrogels containing 10% N-ELR, for example, δ increased from 0.36 ± 0.31° in the C-ELR-free network to 5.37 ± 0.23° at *r*_C/N_ *= 0.75*, measured at 5 Hz (**Figure 2G**). Thus, C-ELR incorporation substantially increased the relative contribution of viscous dissipation while preserving the predominantly elastic character of the hydrogels.

To quantify the additional oscillatory losses associated with C-ELR loading at 37 °C, we defined the excess loss modulus, *ΔG”*, as the difference between the mean *G”* of each C-ELR-containing formulation and that of the C-ELR-free control at each frequency:

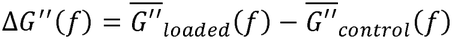

Across all three N-ELR series, *ΔG”* increased with frequency, with the largest excess losses observed at *r*_C/N_ =0.75 (**Figure 2H–J**). To quantify this frequency dependence, we fitted *ΔG” =b + mf* over 1-6 Hz. The fitted slope *m* increased with C-ELR loading in each N-ELR series (**Table S3**). The approximately linear rise over this interval is consistent with a viscous-like contribution. For an ideal viscous element, *G” = ƞω*, where *ω = 2πf*. We therefore expressed the slope per unit angular frequency as an apparent excess viscosity, *ƞ*_Δ,app_ *= m/(2π),* providing an empirical descriptor of the frequency-dependent dissipation introduced upon C-ELR incorporation.

As *r*_C/N_ increased from 0.25 to 0.75, η_Δ_*_,app_* rose from 0.87 ± 0.62 to 18.82 ± 5.42 Pa·s in the 7.5% N-ELR network, from 3.70 ± 0.85 to 17.54 ± 0.72 Pa·s in the 10% network, and from 1.34 ± 1.04 to 24.41 ± 7.49 Pa·s in the 15% network (**Table S3**). In all three series, the mean increase in *ΔG”* was larger between *r*_C/N_ 0.50 and 0.75 than between 0.25 and 0.50, suggesting that the additional dissipative contribution does not necessarily scale proportionally with the nominal C-ELR content and may also depend on the local environment of the condensates within the network. Moreover, at higher C-ELR loadings, the rise in *G”* was already apparent at lower frequencies (**Table S3**). Although this behavior could reflect changes in the underlying relaxation dynamics, a greater amplitude of the dissipative response could also account for the apparent shift toward lower frequencies without requiring a change in characteristic relaxation times.

These results identify C-ELR loading as a design parameter for regulating oscillatory dissipation at comparable elastic storage. The incorporation of mobile polymer chains or transient molecular interactions into permanently crosslinked hydrogels has previously been exploited to introduce additional modes of energy dissipation.^[15,45]^ Here, rather than introducing dynamic junctions into the load-bearing network, we exploit the incorporation of a secondary protein polymer capable of undergoing thermally induced phase separation within a covalently crosslinked matrix. This architecture allows the dissipative response to be modulated through C-ELR content while preserving the nominal concentration, bioactive ligand density and crosslinking chemistry of the structural network.

The greater enhancement of *G”* under conditions favoring C-ELR condensation may be understood in the context of the intrinsic mechanical properties of protein condensates. Although frequently described as liquid-like compartments, protein condensates can exhibit substantial viscoelasticity arising from the collective dynamics of their molecular constituents.^[24,25,46,47]^ In particular, sequence-dependent intermolecular associations can give rise to transient network-like organization within the dense phase, with the strength and dynamics of these associations determining its frequency-dependent mechanical response. ^[24,25]^ For ELRs, thermally induced hydrophobic association, together with electrostatic interactions where complementary charged residues are present, can govern the organization and molecular environment of the condensed phase.^[34]^ Under oscillatory deformation, rearrangement of these interactions and relative motion of the protein chains could therefore provide additional pathways for energy dissipation.

Within the hydrogel, the contribution of these molecular processes to the macroscopic loss modulus will depend on the extent to which deformation of the covalent network is transmitted to the condensed domains. Increasing C-ELR loading is expected to increase the amount of protein available for condensation and may also alter the spatial organization of the condensed phase. Consequently, the greater increase in η_Δ_*_,app_* at higher C-ELR loadings could reflect changes in mechanical coupling between the condensates and the surrounding network, in addition to an increase in the amount of dissipative material. Additional energy dissipation could arise from frictional interactions associated with relative motion between the constituents of the hydrogel, analogous to the molecular friction mechanisms exploited in rapidly damping polymer networks.^[48]^

Importantly, increasing C-ELR loading simultaneously increases the total protein content of the hydrogel, such that changes in local hydration, solvent partitioning, and protein-protein interactions may also influence to its mechanical response independently of phase separation. The changes observed at 4 °C support the existence of such contributions. Futhermore, because rheological measurements at 4 and 37 °C were performed under different immersion conditions (non-immersed and immersed, respectively), the temperature-dependent differences cannot be attributed exclusively to ELR phase transitions. Nevertheless, the more pronounced enhancement of G″ at 37 °C is consistent with the formation of a protein-rich phase providing additional pathways for energy dissipation within the covalent matrix. The *ΔG”* and η_Δ_*_,app_* values describe the additional oscillatory losses and their frequency dependence of the composite hydrogel at 37 °C, rather than the intrinsic rheological properties of the condensates.

**Figure 2.**
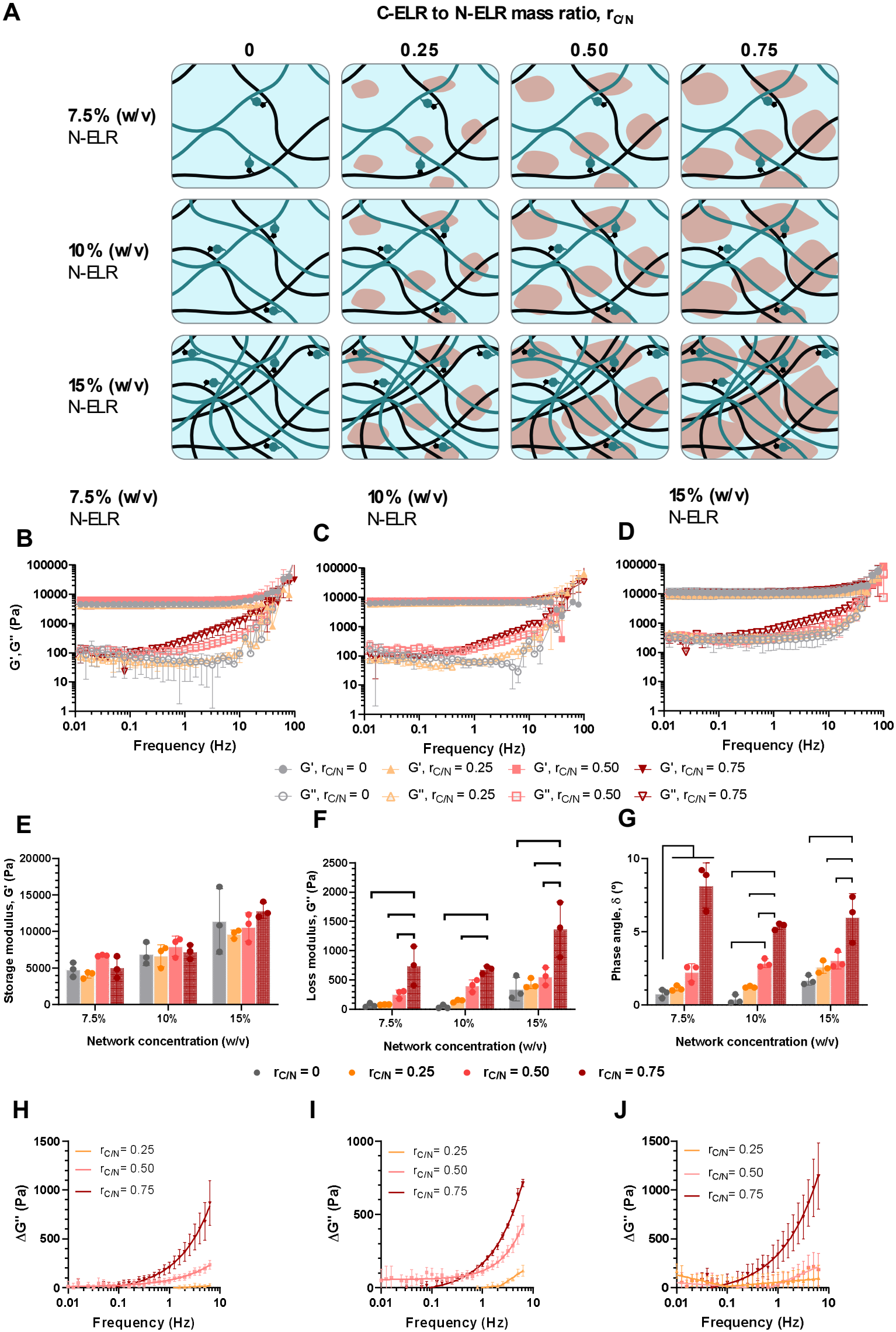
Condensate loading modulates the viscoelastic response of ELR hydrogels. (A) Hydrogel compositions with N-ELR concentrations of 7.5, 10, and 15% (w/v) and C-ELR-to-N-ELR mass ratios (*r*_C/N_) of 0, 0.25, 0.50, and 0.75. (B–D) Frequency sweeps at 37 °C, above the transition temperature (*T*_t_), for 7.5, 10, and 15% N-ELR hydrogels, respectively. Filled and open symbols represent *G’* and *G”*, respectively. (E–G) Comparison of (E) *G’*, (F) *G”*, and (G) phase angle (δ) at 5 Hz across the different hydrogel formulations. Bars represent mean ± standard deviation, with individual points indicating independent measurements (*N=3*). (H–J) Excess loss modulus (*ΔG”*) at 37°C, relative to condensate-free controls at the same N-ELR concentration. Solid lines represent fitted curves.

### 2.3. Condensate-forming protein loading enhances stress retention in covalently crosslinked ELR hydrogels

Having established that C-ELR loading enhances oscillatory dissipation, we next investigated how it influences stress relaxation under sustained deformation. Beyond matrix stiffness, stress-relaxation dynamics influence cell spreading, proliferation, and differentiation by modulating the mechanical resistance encountered during cell-generated deformation and matrix remodeling.^[49,50]^ We therefore characterized the stress-relaxation behavior of hydrogels with varying N-ELR concentrations and C-ELR loadings, both below and above the thermal transition (**Figure 3**).

Below *T*_t_, the stress-relaxation response was primarily governed by the concentration of the covalent network rather than C-ELR loading (**Figure 3A-C**). Increasing N-ELR concentration resulted in a greater fraction of stress being relaxed, whereas varying C-ELR loading produced no systematic changes within a given network concentration. This behavior is consistent with the influence of network composition and hydration on the time-dependent mechanics of covalently crosslinked ELR hydrogels.^[29]^ Notably, although soluble C-ELR contributed to oscillatory losses in some formulations (**Section 2.2**), these changes were not accompanied by appreciable differences in stress relaxation over the investigated timescale.

A markedly different response emerged at 37 °C, under conditions favoring C-ELR condensation. Increasing C-ELR loading enhanced stress retention across all three network concentrations, with the largest change observed in the least concentrated N-ELR network (**Figure 3D-G**). For hydrogels containing 7.5% (w/v) N-ELR, the fraction of stress retained after 1800 s increased from 52.8 ± 8.8% in the C-ELR-free hydrogel to 98.0 ± 5.9% at *r*_C/N_ *= 0.75*. A similar, although less pronounced, response was observed at higher network concentrations, with stress retention increasing from 66.6 ± 12.0% to 93.0 ± 9.6% at 10% (w/v) N-ELR and from 77.0 ± 1.5% to 93.9 ± 6.7% at 15% (w/v) N-ELR.

Importantly, in the C-ELR-free hydrogels, the concentration dependence of stress relaxation reversed between 4 and 37 °C. Increasing N-ELR concentration led to more extensive relaxation at 4 °C and greater stress retention at 37 °C. Thermally induced changes in hydration and association among N-ELR chains could alter how the covalent network accommodates sustained deformation.^[29]^ Given the differences in immersion conditions between temperatures, the respective C-ELR-free networks provide the most appropriate reference for assessing the contribution of C-ELR loading under each experimental condition. At 37 °C, the more concentrated N-ELR hydrogels already retained a greater fraction of stress, which provides context for the smaller increases observed upon adding C-ELR to these networks.

The coexistence of enhanced oscillatory dissipation and greater stress retention is particularly relevant in the context of current strategies for engineering hydrogel viscoelasticity. In networks incorporating reversible host-guest interactions or dynamic covalent bonds, the rearrangement of load-bearing junctions contributes to both energy dissipation and stress relaxation, with the resulting response governed by bond dynamics and network connectivity.^[13,14,51]^ The role of molecular architecture has also been demonstrated in dynamic covalent hydrogels containing ELRs, where polymer molecular weight and degree of functionalization influence stiffness and stress relaxation without changing the underlying crosslink chemistry.^[52]^ A particularly relevant example is the incorporation of liposomes as mobile crosslinking elements in covalent hydrogels exploits the lateral mobility of lipids within the bilayer to introduce molecular rearrangements into covalent networks.^[16]^ Interestingly, hydrogels incorporating liposomes through irreversible covalent bonds exhibited higher *G”* than their reversibly crosslinked hydrazone counterparts, despite the latter exhibiting faster stress relaxation over longer timescales. These findings illustrate how the molecular architecture of a hydrogel can differentially regulate energy dissipation and stress relaxation across distinct timescales, such that greater oscillatory losses do not necessarily translate into faster long-time stress relaxation.

In the present system, the approximately linear increase in *ΔG”* over 1-6 Hz is compatible with an additional viscous contribution acting in parallel with the elastic network, analogous to a Kelvin-Voigt element.^[53]^ However, the stress carried by an ideal viscous element vanishes once the deformation is held constant. Such a description can therefore account for the frequency-dependent increase in oscillatory losses but cannot, by itself, explain the greater fraction of stress retained after 1800 s. The combined response therefore suggests that C-ELR incorporation also modifies the mechanisms through which stress is stored and redistributed within the hydrogel.

Beyond their contribution to oscillatory dissipation, the transient intermolecular associations within protein condensates may enable the condensed phase to sustain mechanical stresses over finite timescales. In several protein condensates, the resistance to deformation has been shown to be dominated by the viscoelastic response of the condensed phase rather than by interfacial forces, consistent with the formation of transient intermolecular networks.^[54]^ Furthermore, the coexistence of mobile protein chains and a dynamically interconnected network of scaffold proteins within multicomponent condensates illustrates how the reversible nature of intermolecular associations can govern mechanical relaxation across different timescales.^[55]^ Although the molecular interactions underlying these responses are not identical to those of C-ELR, similar physical principles may underlie the contribution of the condensed phase to energy dissipation and stress retention within the hydrogel.

From this perspective, C-ELR-containing hydrogels can be considered multiphase materials in which the permanent covalent network, the protein-rich condensed domains, and the aqueous environment collectively determine the time-dependent mechanical response. While rearrangement of transient intermolecular associations within the condensates may contribute to oscillatory dissipation, sustained deformation may additionally involve flow and structural reorganization of the confined condensed phase, friction associated with relative motion between the condensates and the surrounding network, and interfacial rearrangements driven by capillary forces.^[46,54]^ Moreover, the formation of condensates within the N-ELR hydrogel may also alter local hydration and the mobility of interstitial water, influencing solvent redistribution and, consequently, the poroelastic contribution to stress relaxation.^[29,43]^ Collectively, these processes could modify the relative contributions and characteristic times of the relaxation modes accessible to the composite hydrogel.

Importantly, oscillatory shear and stress-relaxation measurements probe different temporal regimes of the material response. Although the individual contributions of condensate viscoelasticity, mechanical coupling, and solvent redistribution cannot be resolved from the present measurements, the coexistence of enhanced oscillatory dissipation and greater stress retention suggests that these responses need not be governed by the same dominant relaxation processes. Thus, the incorporation of a condensate-forming protein polymer provides a means of differentially modulating hydrogel mechanics across distinct temporal regimes.

**Figure 3.**
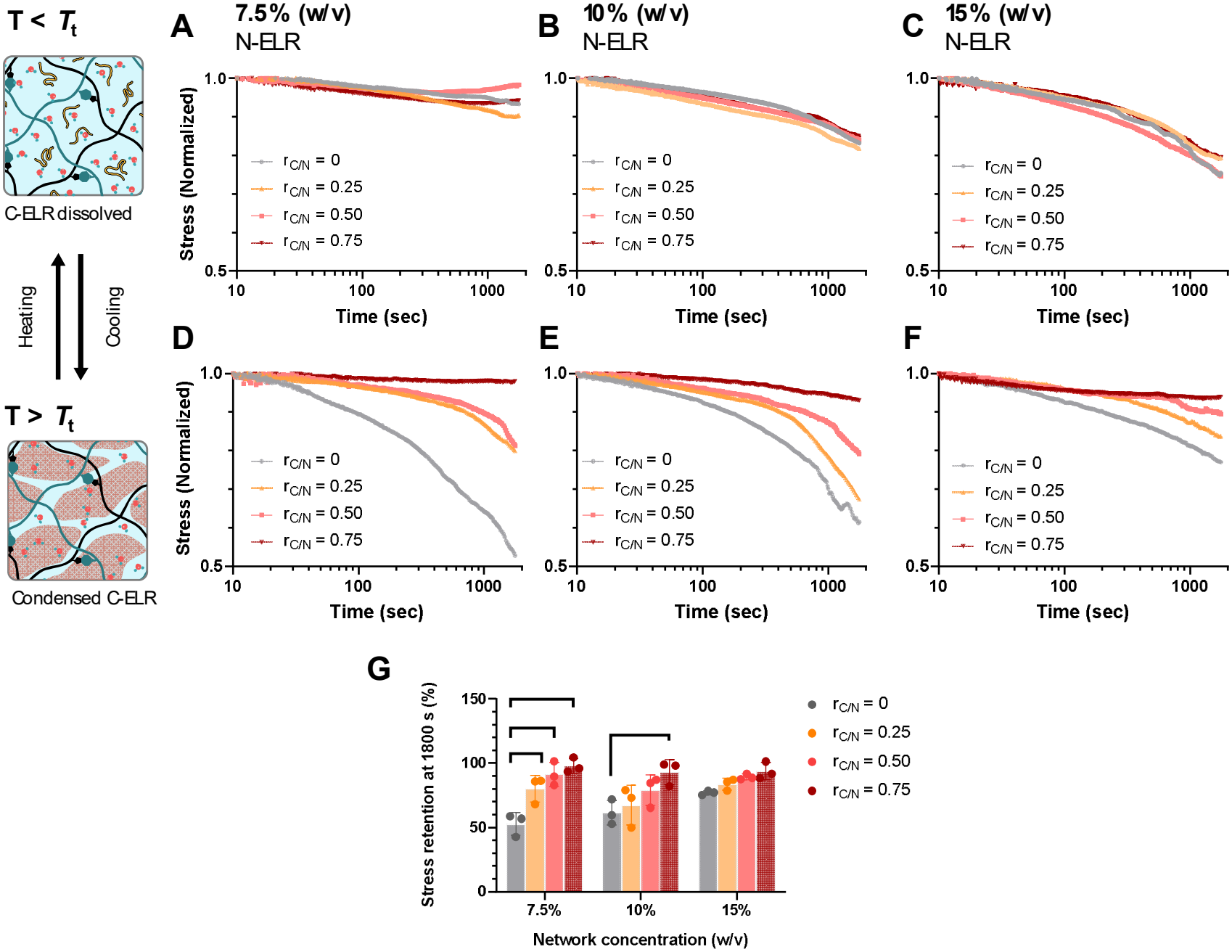
Condensate-mediated modulation of stress relaxation in covalently crosslinked ELR hydrogels. A–F) Stress relaxation of the ELR hydrogels at 4°C (A–C) and 37°C (D–F), below and above the *T*_t_. Within each panel, hydrogels are compared at C-ELR-to-N-ELR mass ratios *r*_C/N_ of 0, 0.25, 0.50, and 0.75. Curves represent the mean of three independent experiments. G) Stress retention at 1800 s at 37 °C. Individual points represent independent experiments; bars and error bars indicate mean ± standard deviation (*N=3*).

### 2.4. Condensate loading modulates cell morphology on ELR hydrogels

Having established the ability of C-ELR incorporation to modulate hydrogel viscoelasticity, we next evaluated the biological performance of these matrices using human foreskin fibroblasts (HFF-1) as a model of mechanosensitive adherent cells. Fibroblasts were cultured on hydrogels with varying N-ELR concentrations and C-ELR loadings to assess cell attachment and morphology within the developed material platform (**Figure 4**). After 24 h, fibroblasts on C-ELR-free hydrogels exhibited extensive spreading, elongated protrusions, and prominent actin bundles across all three network concentrations (**Figure 4A**). These features were largely preserved at low C-ELR loading, whereas higher loadings were associated with a greater prevalence of smaller, less extended cells. This response was particularly evident at the highest C-ELR content (i.e., *r*_C/N_ *= 0.75*), although elongated fibroblasts remained visible in some formulations, indicating morphological heterogeneity within the cell populations.

Quantitative analysis of projected cell area and circularity confirmed that C-ELR incorporation influenced fibroblast morphology across the different network formulations (**Figure 4B,C**). In the softer hydrogels (7.5% N-ELR), higher C-ELR loadings were associated with a trend toward reduced fibroblast spreading and with a significant increase in cell circularity, indicating a shift toward smaller, more rounded morphologies. In the intermediate-stiffness networks (10% N-ELR), fibroblast area did not differ significantly between the C-ELR-free control and *r*_C/N_*= 0.25*, whereas higher C-ELR loading resulted in a significant reduction in spreading, without a significant change in circularity. A similar reduction in fibroblast area was observed in the stiffer networks (15% N-ELR) at higher loadings, whereas circularity showed only a nonsignificant upward trend. Notably, at *r*_C/N_*= 0.75*, fibroblasts in all three network formulations tended to be smaller and more rounded, indicating a consistent trend toward this morphology at high C-ELR content despite differences in network concentration. Additional measurements of major axis length, solidity, and aspect ratio supported these composition-dependent morphological changes, whereas cell density did not differ significantly between formulations (**Figure S10**).

Complementary experiments showed that C-ELR incorporation did not prevent initial fibroblast attachment to the hydrogels, while direct exposure to C-ELR did not significantly affect cellular metabolic activity (**Figure S11**). These results support the short-term cytocompatibility of C-ELR and indicate that the observed morphological changes are unlikely to arise from overt acute cytotoxicity or a complete impairment of cell attachment.

Notably, the morphological differences occurred without statistically significant differences in *G’* between C-ELR-free and highest-loading formulations within each N-ELR concentration series. Previous studies have demonstrated that fibroblast morphology and cytoskeletal organization are sensitive to changes in matrix viscoelasticity beyond those associated with stiffness alone.^[20,56]^ In particular, increased viscous dissipation has been associated with reduced fibroblast spreading on covalently crosslinked hydrogels. ^[56]^ The influence of matrix viscoelasticity also extends to more complex cellular functions, including fibroblast activation, extracellular matrix deposition, and remodeling, with implications for tissue repair and fibrosis.^[57]^ Within this context, the incorporation of genetically engineered, condensate-forming proteins offers an alternative strategy for modulating matrix viscoelasticity while preserving the underlying crosslinking chemistry and density of bioactive ligands. The observed changes in fibroblast morphology provide a biological proof of concept of the relevance of this material design strategy for regulating cell-matrix interactions.

**Figure 4.**
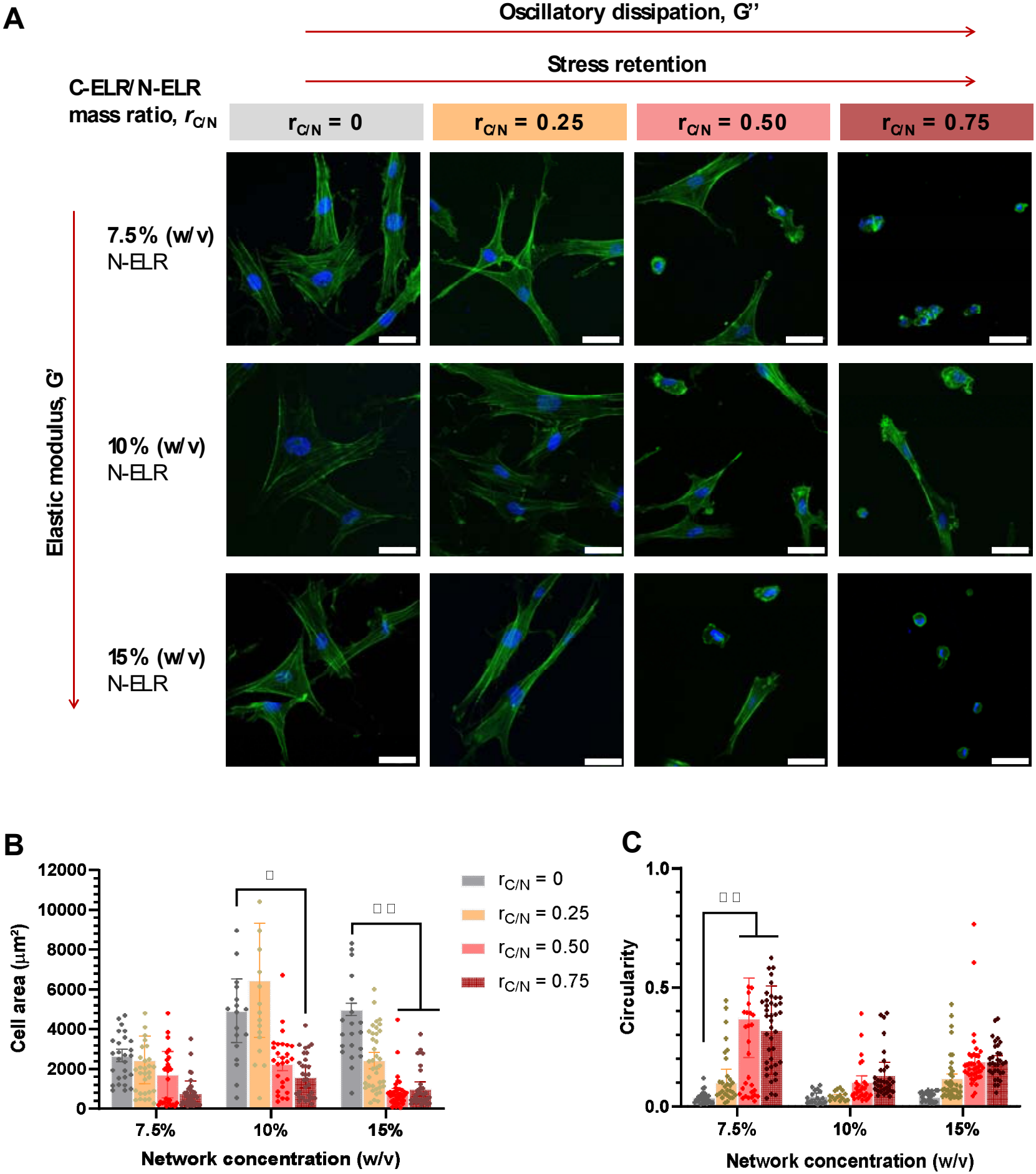
C-ELR content modulates fibroblast spreading on ELR hydrogels. (A) Representative fluorescence images of human foreskin fibroblasts (HFF-1) cultured for 24 h at 37 °C on hydrogels containing 7.5, 10 or 15% (w/v) N-ELR, at *r*_C/N_ of 0, 0.25, 0.50 and 0.75. F-actin is labeled with phalloidin–iFluor 488 (green), and nuclei are stained with DAPI (blue). Scale bars: 50 µm. (B,C) Quantification of projected cell area (B) and circularity (C). Bars represent mean ± standard deviation of hydrogel-level means (*N=2*). Individual cell values are superimposed to illustrate the heterogeneity of the cellular response.

## 3. Conclusion

Here, we demonstrate that incorporating thermoresponsive, condensate-forming protein polymers into covalently crosslinked ELR hydrogels provides an alternative strategy for tuning matrix viscoelasticity through protein phase separation. By varying the concentration of the structural network and the loading of the condensate-forming component, the mechanical response could be systematically modulated without changing the underlying covalent crosslinking chemistry. Under conditions favoring protein condensation, C-ELR incorporation markedly enhanced oscillatory dissipation, with up to a 16-fold increase in *G”* at 5 Hz while maintaining comparable *G’* values. Notably, this enhanced dissipation was accompanied by greater stress retention during sustained deformation, demonstrating that these distinct aspects of the viscoelastic response can be modified through the incorporation of a secondary protein component. The developed hydrogels also supported fibroblast attachment, and cell morphology changed with C-ELR loading. Beyond these findings, the recombinant nature of ELRs offers considerable flexibility to tailor their composition, molecular architecture, and intermolecular interactions through sequence design. This versatility could enable further control over condensate organization and dynamics while opening opportunities to introduce additional functionalities, such as selective biomolecule recruitment and localized bioactivity, without redesigning the structural network. Overall, this approach establishes condensate-forming protein polymers as molecularly programmable building blocks for engineering multifunctional hydrogels with tunable viscoelastic properties, with potential applications in mechanobiology, tissue engineering, and regenerative medicine.

## 4. Experimental Section

### ELR Production

Three ELRs were recombinantly produced: VKV and HRGD6, used as network-forming components (N-ELRs), and a diblock ELR, used as the condensate-forming component (C-ELR). Amino acid sequences and theoretical molecular weights are provided in Table S1. ELRs were expressed and purified following previously reported procedures.^[58]^ Briefly, the encoding sequences were assembled into a modified pET25 expression plasmid and introduced into *Escherichia coli* BLR (DE3). Fermentation was performed in a 15 L fermentor (Applikon) using Terrific Broth (TB) medium supplemented with glycerol.

Bacterial cells were collected by centrifugation and lysed, and the ELRs were purified by three cycles of inverse transition cycling (ITC). Each cycle comprised adding NaCl to a final concentration of 0.5 M and heating above the *T*_t_ to induce coacervation, collecting the protein-rich fraction by centrifugation, and redissolving it in cold ultrapure water overnight. Purified ELR solutions were dialyzed against type I ultrapure water, filtered through 0.22 µm membranes (Nalgene, ThermoFisher), lyophilized, and stored at −20 °C. Purification yields were 0.69 g L^-1^ for HRGD6, 0.98 g L^-1^ for VKV, and 1.4 g L^-1^ for C-ELR, expressed per liter of fermentation culture. Purity and molecular mass were assessed by SDS-PAGE and MALDI-TOF mass spectrometry, respectively, with complementary characterization by ^1^H NMR spectroscopy.

### ELR Functionalization

The two N-ELRs were chemically modified with complementary reactive groups for covalent crosslinking by SPAAC. VKV was functionalized with bicyclononyne (BCN) groups, and HRGD6 with azide groups, yielding VKV-BCN and HRGD6-N_3_, respectively. C-ELR was used without crosslinking-group functionalization. Modification of the N-ELRs targeted the ε-amino groups of lysine residues using N-hydroxysuccinimide-activated reagents. Briefly, lyophilized ELRs were dissolved in dimethylformamide (DMF), followed by addition of (1R,8S,9S)-bicyclo[6.1.0]non-4-yn-9-ylmethyl succinimidyl carbonate (GalChimia, Spain) for VKV or 2-azidoethyl 2,5-dioxopyrrolidin-1-yl carbonate (GalChimia, Spain) for HRGD6. The mixtures were stirred under anhydrous conditions for 48 h at room temperature. Modified ELRs were precipitated with diethyl ether, recovered by centrifugation, and washed three times with acetone.

Following vacuum drying, the products were redissolved in cold ultrapure water, dialyzed to remove residual reagents and by-products, and lyophilized. The degree of functionalization was determined from MALDI-TOF mass shifts and ^1^H NMR signal integration, indicating modification of approximately 60% of the available lysine residues in each N-ELR (**Figures S1, S2)**.

### Hydrogel Preparation

Hydrogels were formed by SPAAC crosslinking of both N-ELRs (i.e., HRGD6-N_3_ and VKV-BCN). Formulations were designated by their initial N-ELR concentration, defined as the combined concentration of the network-forming components before C-ELR incorporation: 7.5, 10, or 15% (w/v). These designations refer to the initial formulation and do not represent the final N-ELR concentration after C-ELR incorporation. C-ELR loading was defined by the mass ratio:

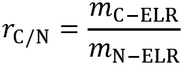

where *m*_N-ELR_ is the combined mass of HRGD6-N_3_ and VKV-BCN. Ratios of 0, 0.25, 0.50, and 0.75 were investigated. The N-ELR concentration was kept constant within each series, and the C-ELR concentration was set as *r*_C/N_× the N-ELR concentration (for example, 10% (w/v) N-ELR with *r*_C/N_= 0.50 contained 5% (w/v) C-ELR). The nominal C-ELR and total protein concentrations of each formulation are given in Table S2.

For C-ELR-free hydrogels, HRGD6-N_3_ and VKV-BCN were dissolved separately in cold ultrapure water and mixed at 4 °C at a 1:1 mass ratio. The mixtures were cast into polydimethylsiloxane molds (PDMS; Sylgard 184; 12mm diameter, 1.5 mm depth) pretreated with 5% Pluronic F-127 and maintained overnight at 4 °C for crosslinking.

For C-ELR-containing hydrogels, C-ELR was first dissolved in the HRGD6-N_3_ solution at 4 °C. Once a homogeneous mixture was obtained, the VKV-BCN solution was added, maintaining the same reactive-group stoichiometry as in the C-ELR-free controls. The total volume per hydrogel was kept constant (200 µL) in all formulations.Casting and crosslinking conditions were identical for all formulations. Before experiments at 37 °C, the hydrogels were immersed in ultrapure water and equilibrated overnight at this temperature to induce C-ELR condensation within the covalent network. C-ELR-free controls underwent the same thermal equilibration procedure.

### Rheological Characterization

Rheological measurements were performed using a stress-controlled rheometer (AR 2000ex, TA Instruments) equipped with a Peltier temperature-control system. A 12-mm stainless-steel parallel plate was used for all strain-amplitude sweeps, frequency sweeps, and stress-relaxation measurements. Cylindrical samples were placed between the plates with a gap of approximately 1 mm, and a normal force of 0.1-0.2 N was applied to ensure contact between the sample and the measuring surfaces. Measurements were performed at 4 and 37 °C. During measurements at 37 °C, hydrogels were immersed in ultrapure water to prevent dehydration. Measurements at 4 °C were performed without immersion to minimize C-ELR loss.

Strain-amplitude sweeps were performed from 0.01 to 20% at a frequency of 1 Hz to determine the linear viscoelastic region of each formulation (Figure S6). Frequency sweeps were subsequently performed from 0.01 to 100 Hz at a fixed strain amplitude of 0.1%.

Comparisons at nominally 5 Hz used the acquired frequency of approximately 5.01 Hz. Excess moduli were calculated relative to condensate-free controls at the same N-ELR concentration. The excess loss modulus, *ΔG” (f)*, was calculated by subtracting *G”* of the C-ELR-free control from *G”* of the corresponding C-ELR-containing formulation at the same nominal N-ELR concentration and frequency.

For stress-relaxation measurements, a step shear strain of 0.5% was applied and held for 1800 s. The first 10 s of each measurement were excluded from the analysis to avoid contributions from the initial instrumental transient. The relaxation modulus, *G(t)*, was normalized to its value at 10 s, *G(10 s)*. Stress retention at the end of the measurement was expressed as *G(1800 s)/G(10 s)*, multiplied by 100 when reported as a percentage.

### Cell Culture

Human foreskin fibroblasts (HFF-1) were purchased from Cytion and cultured in high-glucose Dulbecco’s modified Eagle’s medium (DMEM; Gibco), supplemented with 10% fetal bovine serum (FBS) and 1% penicillin–streptomycin. Cells were maintained at 37 °C in a humidified atmosphere containing 5% COD. For subculture, cells were detached using 0.25% trypsin–EDTA. Cells were tested for mycoplasma contamination, with negative results.

### Cell Culture on Hydrogels and Fluorescence Staining

HFF-1 cells were seeded onto the surface of C-ELR-free and C-ELR-containing hydrogels previously equilibrated overnight at 37 °C. Cells were seeded at a density of 5000 cells cm^-2^ and cultured for 24 h at 37 °C in a humidified atmosphere containing 5% CO_2_, using the corresponding culture media for HFF-1. Following culture, samples were fixed with 4% paraformaldehyde for 30 min and washed twice with Dulbecco’s phosphate-buffered saline (DPBS; Gibco) for 5 min per wash. Cells were permeabilized with 0.5% Triton X-100 (Sigma-Aldrich) for 10 min and washed twice with DPBS. Samples were subsequently blocked with 1% bovine serum albumin (BSA;

Sigma-Aldrich) for 30 min. Filamentous actin was labeled by incubation with iFluor 488-conjugated phalloidin (Cayman Chemical Company) for 45 min, followed by two 5 min washes with DPBS. Nuclei were stained with DAPI for 15 min, and samples were washed twice with DPBS for 5 min per wash.

### Image Acquisition and Morphological Analysis

Fluorescence images of HFF-1 cells cultured on the hydrogels were acquired using a TCS SP8 confocal microscope (Leica) equipped with a 405 nm laser and a pulsed white-light laser, using a 40× oil-immersion objective (HC PL Apo 40×/1.30 Oil CS2). Multiple fields were imaged for each condition.

Image analysis was performed using ImageJ/Fiji and CellProfiler. Projected cell area, circularity, major axis length, aspect ratio and solidity were quantified from segmented cell objects. Projected cell area was defined as the area occupied by each segmented cell.

Circularity, termed FormFactor in CellProfiler, was calculated as *4πA/P*^2^, where *A* is the cell area and *P*is the cell perimeter. Major and minor axis lengths were defined as the lengths of the corresponding axes of an ellipse with the same normalised second central moments as the segmented cell. Aspect ratio was calculated as the major-to-minor axis length ratio. Solidity was calculated as the ratio of cell area to convex hull area. Cell density was determined by counting the nuclei identified in each image. Sampling details and the statistical treatment of measurements are provided in the Statistical Analysis section.

### Statistical Analysis

Statistical analyses were performed using GraphPad Prism 8 (GraphPad Software). Rheological measurements were performed using three independent replicates per condition, and results are presented as mean ± standard deviation (SD). Mechanical data were analyzed separately at each temperature using two-way analysis of variance (ANOVA) followed by Tukey’s multiple comparisons test.

For HFF-1 morphological analyses, two hydrogels were analyzed per condition. Morphological parameters were measured in individual cells (18–40 cells per condition in total across the two hydrogels) and averaged within each hydrogel. Cell density was calculated for each image by dividing the number of nuclei by the field area (0.08463 mm^2^), expressed as cells/mm^2^, and averaged within each hydrogel. Hydrogel-level means were treated as independent replicates (n = 2 per condition) and analyzed using two-way ANOVA followed by Tukey’s multiple comparisons test. Statistical significance was defined as *p < 0.05*. Significance levels are indicated as follows: *\*p < 0.05*, *\*\* p < 0.01*, *\*\*\* p < 0.001*, *\*\*\*\* p < 0.0001*

## Acknowledgements

The authors thank Rocío García Lera for support with ELR production and purification. During the preparation of this work, the authors used ChatGPT exclusively to refine and modify phrasing within the manuscript. After using this tool, the authors reviewed and edited the content as needed and take full responsibility for the content of the publication.

## Notes

### Competing Interest Statement

The authors have declared no competing interest.

