## Supplementary information for "Confined coacervation redistributes mechanical dissipation across timescales in elastin-like recombinamer hydrogels"

E-mail: sergio.acosta@uva.es, carlos.roca@uva.es


### Contents



| | | |
|---|---|---|
| **Supporting Experimental Section** | | |
| Differential Scanning Calorimetry | | 2 |
| Fluorescent Labeling of ELRs | | 2 |
| Confocal Microscopy of ELRs | | 2 |
| Cytotoxicity assay | | 3 |
| Early Adhesion Assay | | 3 |
| **Supplementary Tables** | | |
| Table S1 | ELR sequences, functionalization, and molecular masses | 4 |
| Table S2 | Nominal composition of the hydrogel formulations. | 5 |
| Table S3 | Excess loss modulus and apparent viscosity analysis | 6 |
| **Supplementary Figures** | | |
| Figure S1 | $^1H$ NMR characterization and functionalization of ELRs | 8 |
| Figure S2 | MALDI-TOF mass spectrometry of the ELRs | 9 |
| Figure S3 | Thermal characterization of N-ELRs and C-ELR by DSC | 10 |
| Figure S4 | Confocal imaging of C-ELR and V-V condensates in solution | 11 |
| Figure S5 | Spatial distribution of N-ELR and C-ELR within hydrogels | 12 |
| Figure S6 | Strain-amplitude sweeps and linear viscoelastic regime | 13 |
| Figure S7 | Oscillatory frequency sweeps at 4 °C | 13 |

| | | |
|---|---|---|
| Figure S8 | Storage modulus, loss modulus, and phase angle at 4 °C | 14 |
| Figure S9 | Frequency-dependent phase angle at 4 and 37 °C | 14 |
| Figure S10 | Fibroblast cell density and additional morphological parameters | 15 |
| Figure S11 | C-ELR cytocompatibility and early fibroblast adhesion | 17 |
| References | | 18 |



### Supporting Experimental Section

*Differential Scanning Calorimetry*: ELR solutions were prepared at 50 mg $mL^{-1}$ in ultrapure water at pH 7 or Dulbecco’s phosphate-buffered saline (DPBS). Measurements were performed using a Mettler Toledo 822e differential scanning calorimeter equipped with a liquid-nitrogen cooling accessory. A 20 µL aliquot of each solution was loaded into a hermetically sealed 40 µL aluminum crucible, and an equal volume of the corresponding solvent was used as the reference. Samples were held at 5 °C for 5 min and heated to 60 °C at 5 °C $min^{-1}$ under nitrogen. The transition temperature, $T_t$, was determined from the minimum of the endothermic peak.

*Fluorescent Labeling of ELRs*: HRGD6-$N_3$ was labeled after azide functionalization using fluorescein (FAM-NHS ester, lumiprobe), and C-ELR was labeled with cyanine5 (Cy5-NHS ester, Lumiprobe). Each ELR was dissolved at 10 mg $mL^{-1}$ in anhydrous DMSO, and the corresponding fluorophore was added at a 1:1 fluorophore-to-ELR molar feed ratio. Reactions were performed for 24 h at room temperature under stirring in a nitrogen atmosphere and protected from light. The labeled ELRs were dialyzed, filtered, lyophilized and stored at -20ºC protected from light until further use.

*Confocal Microscopy of ELRs*: Confocal imaging of ELRs in solution and within hydrogels was performed using a TCS SP8 confocal microscope (Leica Microsystems) equipped with a pulsed white-light laser and a 40× or 100× oil-immersion objective. Samples were imaged using a previously described setup consisting of a glass slide (Fisherbrand, 12373118) equipped with an incubation chamber assembled from an adhesive spacer frame (Frame-Seal, Bio-Rad, SLF0601) and a cover glass (Epredia, 15747592).[1] In all experiments, fluorescently labeled ELRs were mixed with their respective unlabeled counterparts at a labeled-to-unlabeled mass ratio of 1:10.

For imaging in solution, C-ELR was dissolved in ultrapure water at 250 µM and imaged at 37 °C. For two-component imaging, V-V (MESLLP-$(VPGVG)_{100}$-V) was recombinantly produced and fluorescently labeled with TAMRA as previously reported.[1] C-ELR and V-V were mixed in ultrapure water at a final concentration of 250 µM and imaged at 37 °C. For visualization, the TAMRA and Cy5 fluorescence channels were pseudocolored blue and red, respectively.

For hydrogel imaging, fluorescein-labeled HRGD6-$N_3$ and Cy5-labeled C-ELR were used to visualize the polymer network and the phase-separating component, respectively. Hydrogels were prepared at a nominal N-ELR concentration of 10% (w/v) and $r_{\mathrm{C/N}} = 0.50$, corresponding to a nominal C-ELR concentration of 5% (w/v), and equilibrated at 37 °C. Fluorescein and Cy5 signals were analyzed in two confocal fields using Coloc2 in Fiji. Pearson’s correlation coefficient was used to quantify the correlation between channel intensities, and thresholded Manders’ coefficients were calculated using automatic Costes thresholds. tM1 denotes the fraction of thresholded HRGD6 fluorescence coinciding with above-threshold C-ELR fluorescence, and tM2 denotes the reciprocal fraction for C-ELR fluorescence.

*Cytotoxicity assay:* The cytotoxicity of C-ELR was assessed using the resazurin-reduction assay, Alamar Blue (Invitrogen, Thermo Fisher Scientific). Two-fold serial dilutions of C-ELR were prepared in DMEM culture medium, ranging from 100 to 1.56 mg $mL^{-1}$. HFF-1 cells were seeded in 48-well plates and incubated with the different C-ELR concentrations for 24 h at 37 °C in a humidified atmosphere with 5% $CO_2$. After incubation, Alamar Blue reagent was added and incubated for the time recommended by the manufacturer. Fluorescence was measured using a SpectraMax M2e plate reader (Molecular Devices), and cell viability was expressed as a percentage relative to the untreated control. Each condition was assessed in triplicate, including cell-free blanks to correct for background fluorescence.

*Early Adhesion Assay:* C-ELR-free control hydrogels and C-ELR-containing hydrogels (7.5% (w/v) initial N-ELR concentration, $r_{\mathrm{C/N}} = 0.50$) were prepared as described in the *Experimental section* of the main text. The hydrogels were equilibrated at 37 °C for 1 h to induce C-ELR condensation, blocked with 1% (w/v) bovine serum albumin

(BSA) for 30 min at 37 °C, and washed three times with 1× DPBS (Gibco). HFF-1 cells were seeded at 5000 cells $cm^{-2}$ and fixed after 4 h with 4% paraformaldehyde. The actin cytoskeleton was stained with phalloidin–iFluor 488 conjugate (Cayman Chemical Company), and nuclei were stained with DAPI. Images were acquired using a Nikon Eclipse Ti-E inverted fluorescence microscope with 10× and 20× objectives.

**Table S1.** Amino-acid sequences, theoretical and experimental molecular weights of the ELRs used in this study.

| ELR | Sequence (aa) | Theo. $M_w$[a] (Da), unmodified | Exp. $M_w$[b] (Da), unmodified | Functionalization | Theo. $M_w$[c] (Da), modified | Exp. $M_w$[b] (Da), modified |
|---|---|---|---|---|---|---|
| Structural ELR, VKV (N-ELR) | $[(VPGVG)_5VPGKG]_{24}$ VPGKGVPGVGVPGVGVPGVGVPGV | 60,394 | 60202 ± 6.35 | Bicyclooctyne (BCN) | 62,928 | 63610.3 ± 10.5 |
| Cell-adhesive ELR, HRGD6 (N-ELR) | $\{[(VPGIG)_4VPGKG(VPGIG)_2]_4AVTGRGDSPASS\}_6$ | 60,650 | 61377 ± 61.5 | Azide ($N_3$) | 62,277 | 63044± 10.44 |
| Condensate-forming ELR (C-ELR) | $[(VPGIG)_4VPGKG]_{10}$ $[(VPGIG)_4 VPGEG]_{10}$ | 43,449 | 43,210 ± 2.65 | None | n.a. | n.a. |

[a)] The theoretical molecular weight (Theo. $M_w$) was calculated with the ProtParam tool.[2]

[b)] The experimental Mw (Exp. $M_w$) was measured by mass spectroscopy (Figure S2).

[c)] Theoretical molecular weights of the functionalized ELRs were calculated by adding to the theoretical molecular weight of the corresponding unmodified polymer the mass increase associated with the modification of approximately 60% of the 24 lysine residues of each polymer (14.4 residues; + 176 Da per bicylooctyne group and +113Da per azide group). The degree of functionalization (~60%) was determined experimentally from $^1H$ NMR integration (Figure S1) and MALDI-TOF mass shifts (Figure S2).

**Table S2.** Nominal composition of the hydrogel formulations.

| Initial N-ELR [a] (% w/v) | $r_{C/N}$ [b] | C-ELR [c] (% w/v) | Total protein [d] (% w/v) | Total protein [d] (mg $mL^{-1}$) |
| --- | --- | --- | --- | --- |
| 7.5 | 0 | 0 | 7.5 | 75 |
| | 0.25 | 1.875 | 9.375 | 93.75 |
| | 0.50 | 3.75 | 11.25 | 112.5 |
| | 0.75 | 5.625 | 13.125 | 131.25 |
| 10 | 0 | 0 | 10 | 100 |
| | 0.25 | 2.5 | 12.5 | 125 |
| | 0.50 | 5 | 15 | 150 |
| | 0.75 | 7.5 | 17.5 | 175 |
| 15 | 0 | 0 | 15 | 150 |
| | 0.25 | 3.75 | 18.75 | 187.5 |
| | 0.50 | 7.5 | 22.5 | 225 |
| | 0.75 | 11.25 | 26.25 | 262.5 |

[a] N-ELR is the combined concentration of HRGD6-$N_3$ and VKV-BCN (1:1 by mass) in the formulation before C-ELR incorporation.

[b] $r_{C/N} = m_{C-ELR} / m_{N-ELR}$

[c] C-ELR concentration = $r_{C/N}$ × N-ELR concentration

[d] Total protein = N-ELR + C-ELR, calculated without correcting for volume changes. Each hydrogel was prepared in a total volume of 200 µL.

**Table S3.** Linear regression parameters of the excess loss modulus, apparent viscosity increments, and loss modulus threshold frequencies for condensate-loaded ELR hydrogels.

| N-ELR (% w/v) | $r_{C/N}$ | Linear regression equation[a], $\Delta G''$ (Pa) | $R^2$ [a] | Slope (Pa $Hz^{-1}$), [a] $m_\Delta$ ± SE | Apparent viscosity increment, [b] $\eta_{\Delta,app}$ ± SE (Pa·s) | $f_{100}$ [c] (Hz) |
|---|---|---|---|---|---|---|
| 7.5 | 0.25 | $\Delta G'' = -7.96 + 5.48f$ | 0.7313 | 5.48 ± 3.89 | 0.87 ± 0.62 | 10 |
| 7.5 | 0.50 | $\Delta G'' = 56.35 + 28.73f$ | 0.9677 | 28.73 ± 5.80 | 4.57 ± 0.92 | 2.95 |
| 7.5 | 0.75 | $\Delta G'' = 119.57 + 118.22f$ | 0.9881 | 118.22 ± 34.08 | 18.82 ± 5.42 | 0.76 |
| 10 | 0.25 | $\Delta G'' = -26.95 + 23.26f$ | 0.9732 | 23.26 ± 5.32 | 3.70 ± 0.85 | 6.31 |
| 10 | 0.50 | $\Delta G'' = 56.71 + 59.52f$ | 0.9968 | 59.52 ± 8.96 | 9.47 ± 1.43 | 2.24 |
| 10 | 0.75 | $\Delta G'' = 64.02 + 110.22f$ | 0.9940 | 110.22 ± 4.49 | 17.54 ± 0.72 | 1.01 |
| 15 | 0.25 | $\Delta G'' = 47.93 + 8.44f$ | 0.7419 | 8.44 ± 6.53 | 1.34 ± 1.04 | 3.44 |
| 15 | 0.50 | $\Delta G'' = 13.53 + 37.47f$ | 0.8526 | 37.47 ± 12.64 | 5.96 ± 2.01 | 1.67 |
| 15 | 0.75 | $\Delta G'' = 236.15 + 153.40f$ | 0.9890 | 153.40 ± 47.08 | 24.41 ± 7.49 | 0.45 |

[a] The excess loss modulus was calculated as $\Delta G''(f) = \overline{G''}_{loaded}(f) - \overline{G''}_{control}(f)$, using condensate-free controls at the same N-ELR concentration. Equations and $R^2$ values describe ordinary least-squares regressions of the mean difference curves over 1–6 Hz, according to $\Delta G'' = b_\Delta + m \cdot f$ . Values at exactly 1 and 6 Hz were interpolated linearly in log-frequency within each sweep, retaining the seven acquired interior frequencies. $\Delta G''$ slopes are reported as differences between mean replicate slopes ± propagated SE, calculated as $SE = \surd(SD^2_{(m,loaded)}/n_{loaded} + SD^2_{(m,control)}/n_{control})$, assuming independent groups. All groups comprised three independent sweeps.

[b] The apparent viscosity increment, $\eta_{\Delta,app}$, was defined as the slope of the excess loss modulus with respect to angular frequency, $\omega = 2\pi f$, over the frequency range $f$ = 1–6 Hz. Expressing the regression in note [a] in terms of $\omega$ gives $\Delta G'' = b_\Delta + \eta_{\Delta,app}\omega$, where $\eta_{\Delta,app} = m_\Delta/(2\pi)$. This parameter describes how much faster $G''$ increases with angular frequency in the condensate-loaded hydrogels than in the condensate-free control at the same N-ELR concentration. Values are reported as $\eta_{\Delta,app} \pm SE_\eta$ , where $SE_\eta = SE_{(m)/(2\pi)}$.

[c] $f_{100}$ is the frequency above 0.40 Hz at which the original mean $G''$ exceeds its low-frequency reference by 100 Pa. The reference was calculated by averaging $G''$ over the

acquired frequencies between approximately 0.10 and 0.40 Hz. This descriptor quantifies the rise in $G''$ relative to its own baseline, rather than its difference from the control, and does not define an intrinsic relaxation frequency. Dashes indicate that the criterion was not met.

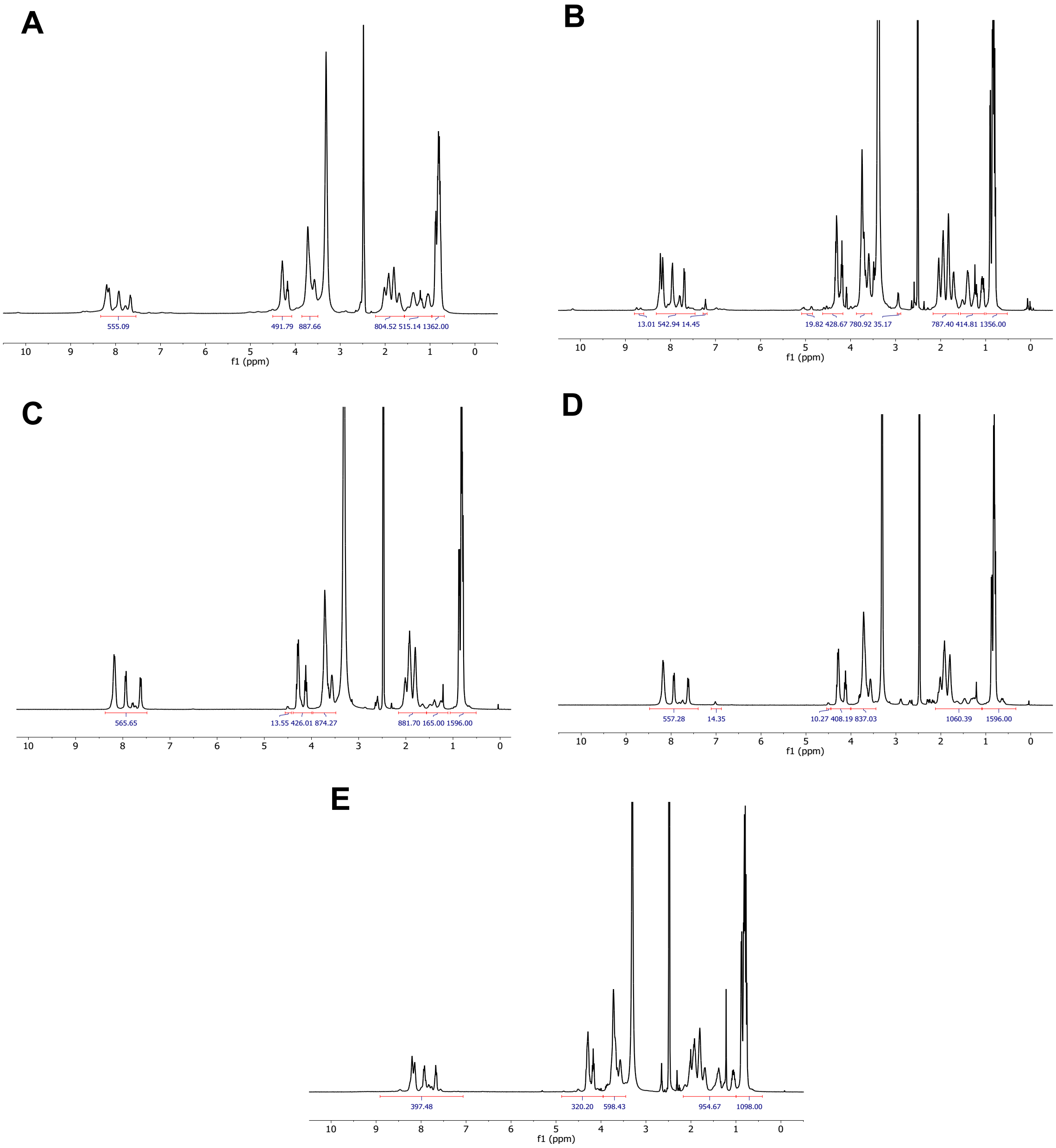


**Figure S1. $^1H$ NMR characterization of the ELRs.**

$^1H$ NMR spectra of the N-ELRs, (A, B) HRGD6 and (C, D) VKV, before and after functionalization with azide and bicyclononyne groups, respectively, and (E) of the condensate-forming ELR, C-ELR.

Functionalization of HRGD6 and VKV introduced carbamate linkages at the lysine side-chain amino groups, giving rise to a characteristic carbamate N-H signal at approximately 7 ppm. Integration of this signal indicated approximately 14 modified lysine residues per ELR chain, corresponding to approximately 60% of the 24 lysine residues present in each N-ELR.

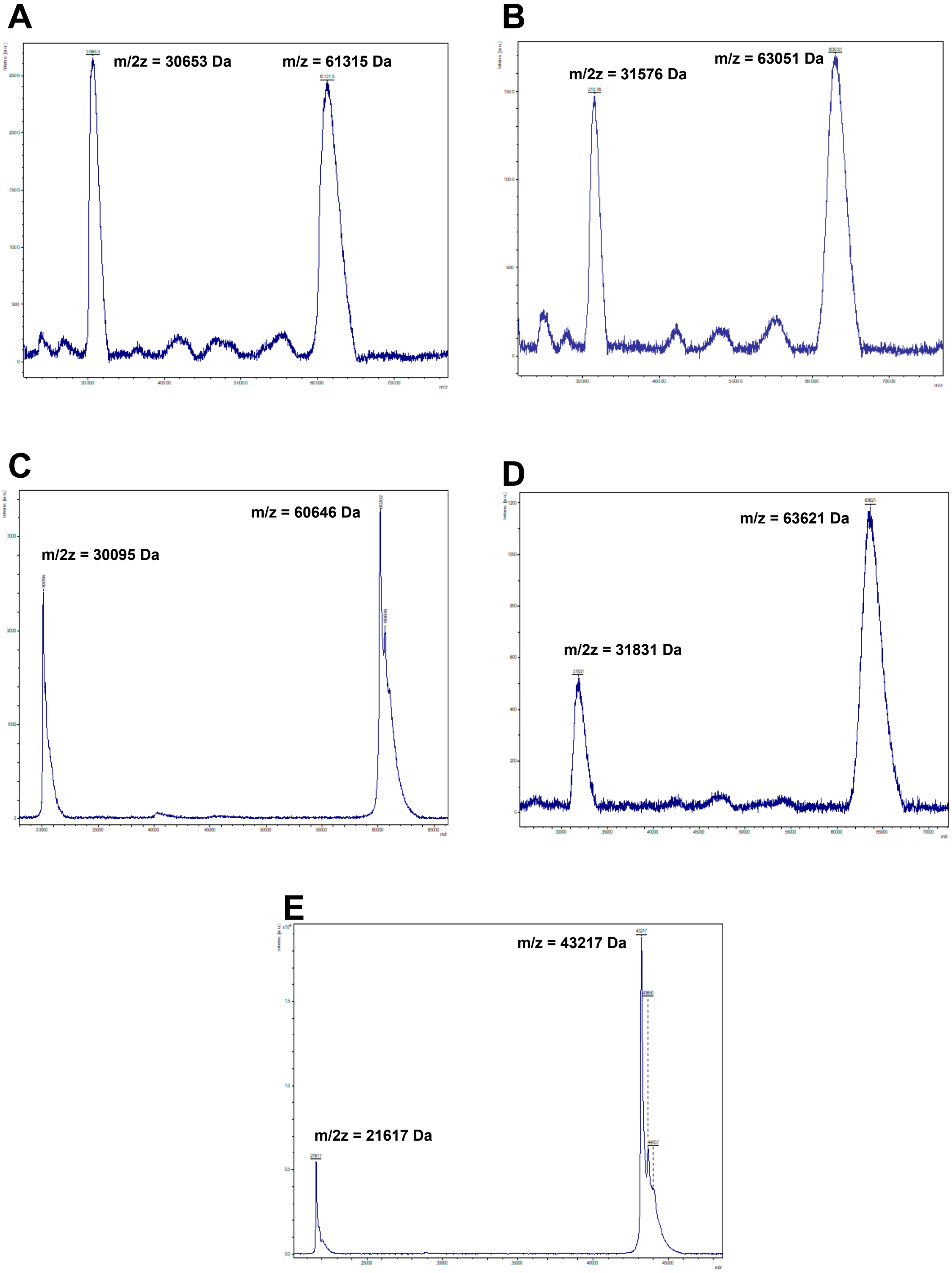


**Figure S2. MALDI-TOF mass spectrometry characterization of the ELRs.**

Mass spectra of HRGD6 before (A) and after azide functionalization (B; HRGD6-$N_3$), and VKV before (C) and after bicyclononyne functionalization (D; VKV-BCN). E) Mass spectrum of the unmodified condensate-forming diblock, C-ELR. Peaks corresponding to singly and doubly charged ions are labeled with their respective mass-to-charge ratios ($m/z$ and $m/2z$).

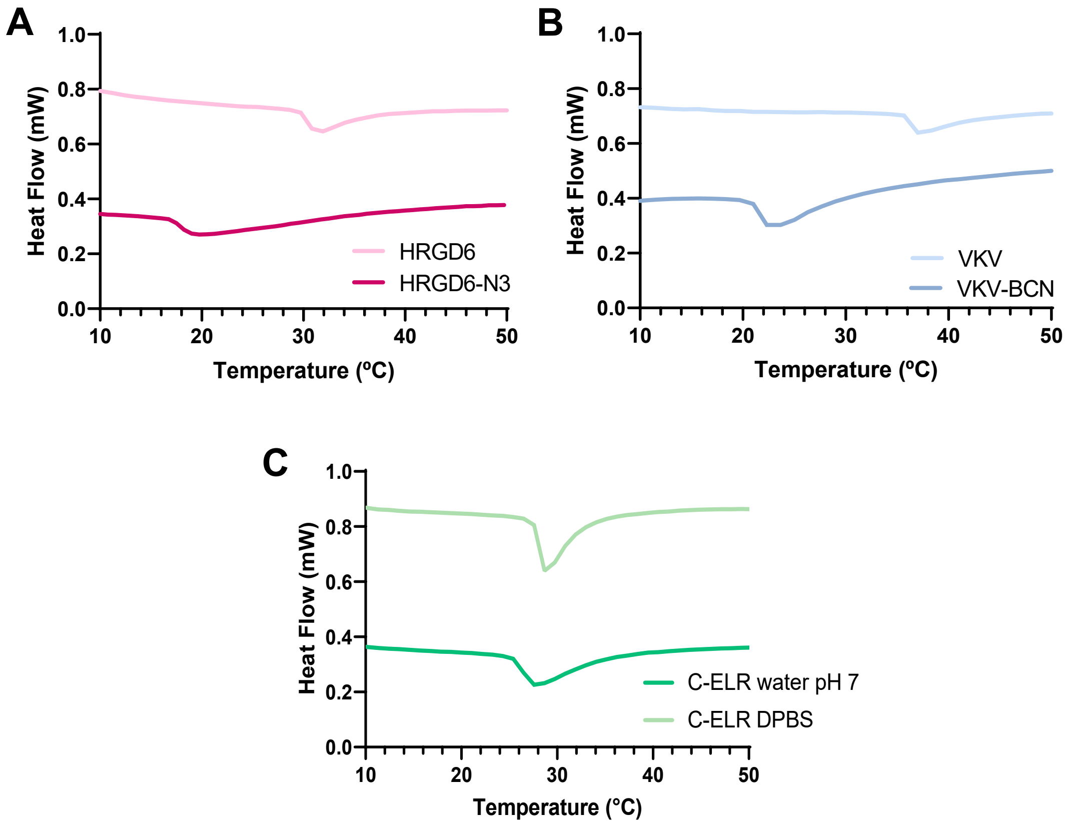


**Figure S3. Thermal characterization of N-ELRs and C-ELR.**

Differential scanning calorimetry (DSC) thermograms of A) HRGD6 and HRGD6-$N_3$ in Dulbecco’s phosphate-buffered saline (DPBS), B) VKV and VKV-BCN in DPBS, and C) C-ELR in ultrapure water (pH 7) and DPBS.

The C-ELR exhibited a thermal transition below 37 °C in both aqueous solvents (27.7±0.2°C in water and 29.2±0.4°C in DPBS). The modest increase in $T_t$ between media indicates that the LLPS is sensitive to solution conditions, consistently with previous results.[1]

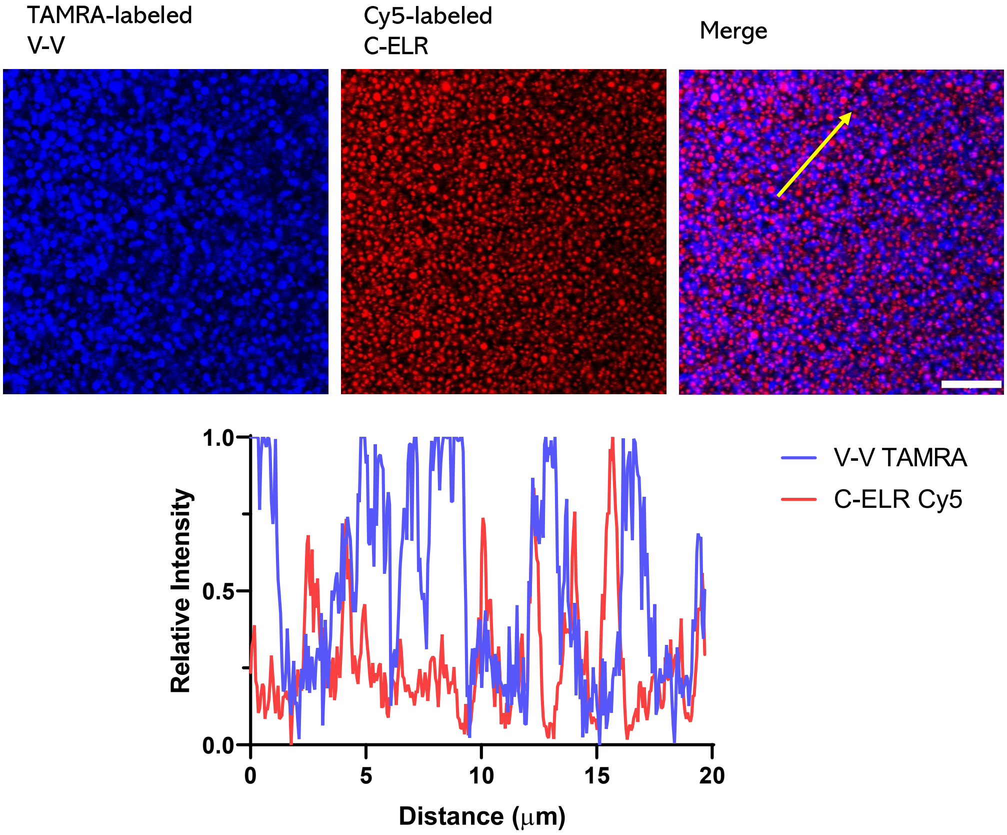


**Figure S4. C-ELR coacervate into distinct condensate domains in aqueous solution in the presence of a non-charged ELR.** (A) Confocal fluorescence images of a mixture of C-ELR and the uncharged ELR V-V [MESLLP-(VPGVG)$_{100}$-V] in water at 37 °C (250 μM each). TAMRA-labeled V-V is pseudocolored blue (left), and Cy5-labeled C-ELR is pseudocolored red (middle). The merged image (right) shows coexisting V-V and C-ELR-rich condensates. Scale bar, 10 μm. (B) Relative fluorescence intensity profiles of TAMRA-labeled V-V (blue) and Cy5-labeled C-ELR (red) along the yellow arrow in the merged image. Each profile was normalized to its maximum intensity.

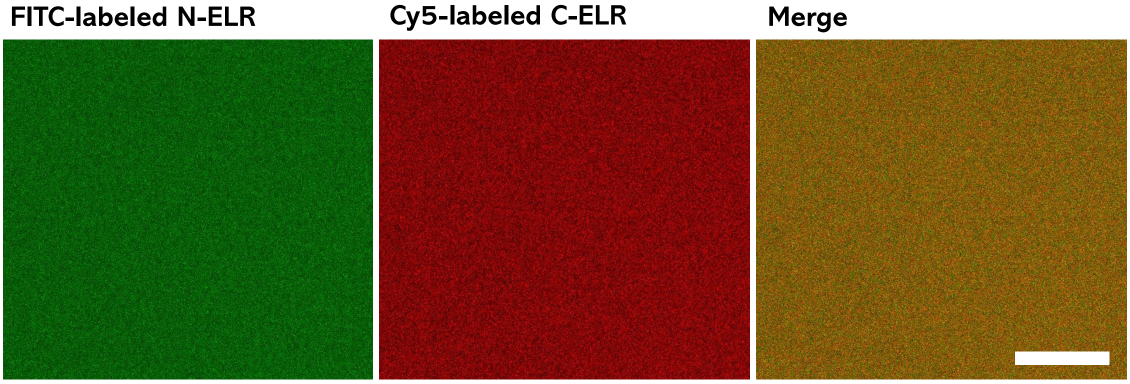



**Figure S5. Spatial distribution of network-forming and condensate-forming ELRs within the hydrogel at 37 °C.**

Representative confocal fluorescence images of a hydrogel containing 10% (w/v) N-ELRs and 5% (w/v) C-ELRs, corresponding to a C-ELR-to-N-ELR mass ratio of 0.5. FITC-labeled HRGD6 identifies the N-ELR, whereas Cy5-labeled C-ELR identifies the condensed phase. Scale bar, 5 μm.

At 37 °C, the fluorescence intensities of FITC-labeled HRGD6 and Cy5-labeled C-ELR were weakly correlated (Pearson’s $r = 0.13 \pm 0.02$). Thresholded Manders’ coefficients showed partial, asymmetric overlap, with 15.8 ± 5.0% of HRGD6 fluorescence coinciding with above-threshold C-ELR signal and 44.8 ± 0.6% of C-ELR fluorescence coinciding with above-threshold HRGD6 signal.

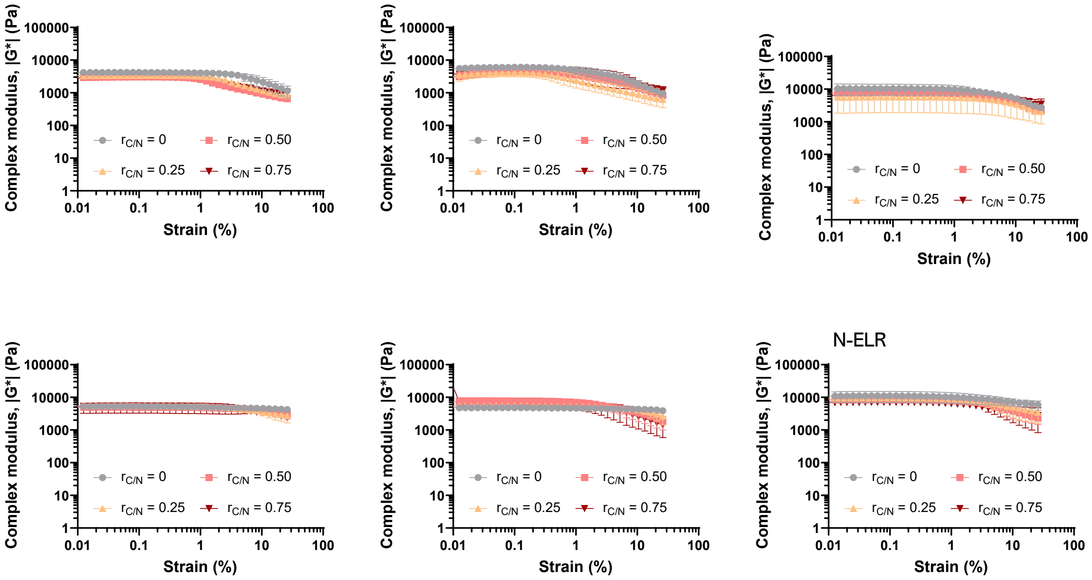


**Figure S6. Oscillatory strain-amplitude sweeps to assess the linear viscoelastic regime of the condensates-loaded hydrogels.**

A–F) Complex shear modulus, $(|G|*)$, as a function of oscillatory shear strain amplitude at a fixed frequency of 1 Hz. Measurements were performed at 4 °C (A–C) and 37 °C (D–F), below and above the $T_t$, respectively. Data are presented as mean ± standard deviation from three independent samples.

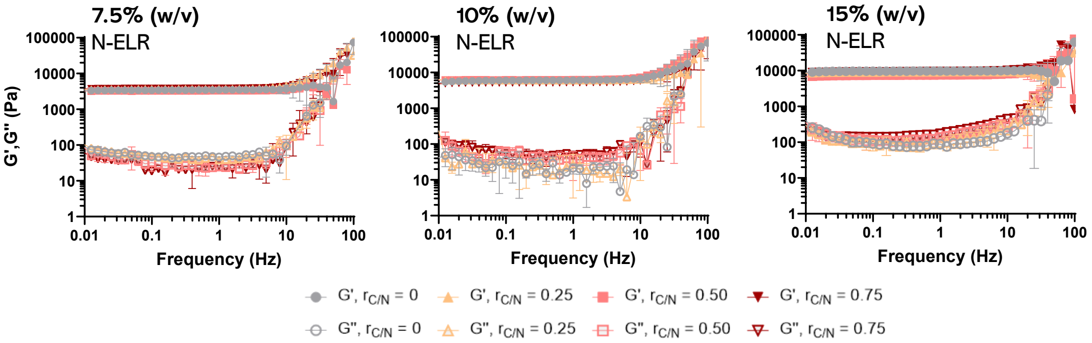


**Figure S7. Oscillatory frequency sweeps at 4 °C, below the transition temperature ($T_t$), for (A) 7.5, (B) 10, and (C) 15% N-ELR hydrogels.** Filled and open symbols represent $G'$ and $G''$, respectively. Data are presented as mean ± standard deviation ($N = 3$).

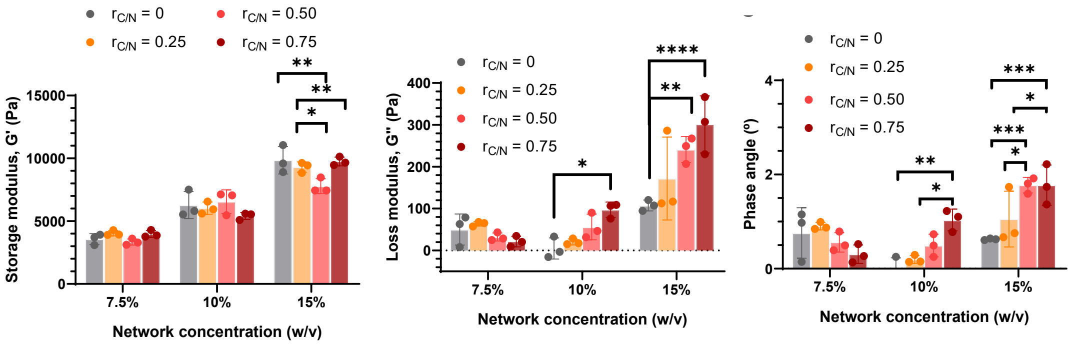


**Figure S8. Rheological characterization of the N-ELR hydrogels loaded with C-ELR below the transition temperature.**

A–C) Storage modulus ($G'$), loss modulus ($G''$), and phase angle (δ), respectively, for hydrogels of different compositions, measured at 5 Hz and 4 °C. Bars represent mean ± SD, and individual data points correspond to independent hydrogel samples. Statistical analysis: two-way ANOVA followed by Tukey’s multiple comparisons; $* \, p < 0.05$, $** \, p < 0.01$, $*** \, p < 0.001$, $**** \, p < 0.001$.

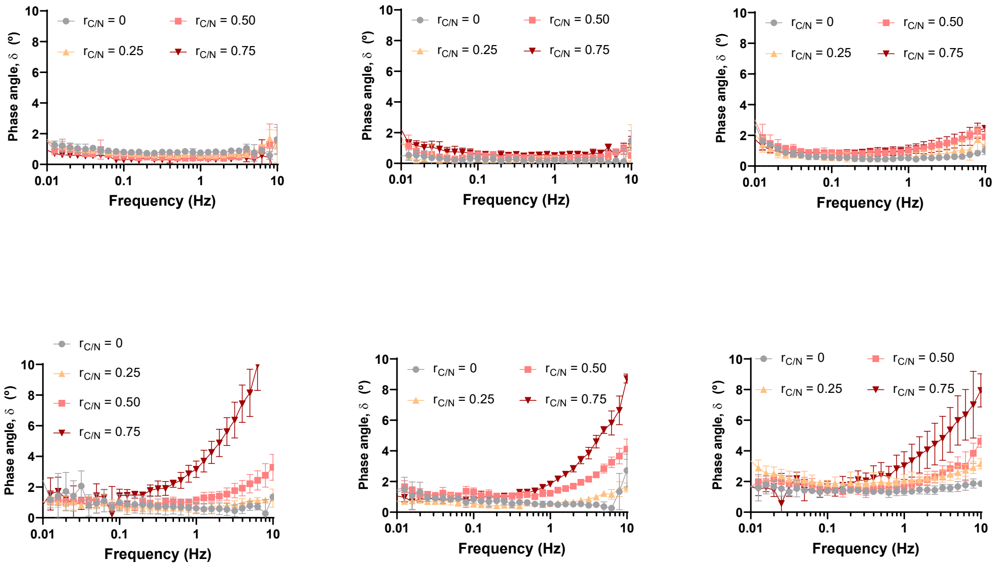


**Figure S9. Frequency-dependent phase angle of covalently crosslinked ELR hydrogels.**

Phase angle (δ) as a function of oscillation frequency at 4 °C (A–C) and 37 °C (D–F), below and above the $T_t$, respectively. Network-forming ELR (N-ELR) concentrations are 7.5% (w/v) (A,D), 10% (w/v) (B,E), and 15% (w/v) (C,F). Within each panel, hydrogels are compared at $r_{C/N}$ of 0, 0.25, 0.50, and 0.75. Data are presented as mean ± standard deviation ($N = 3$).

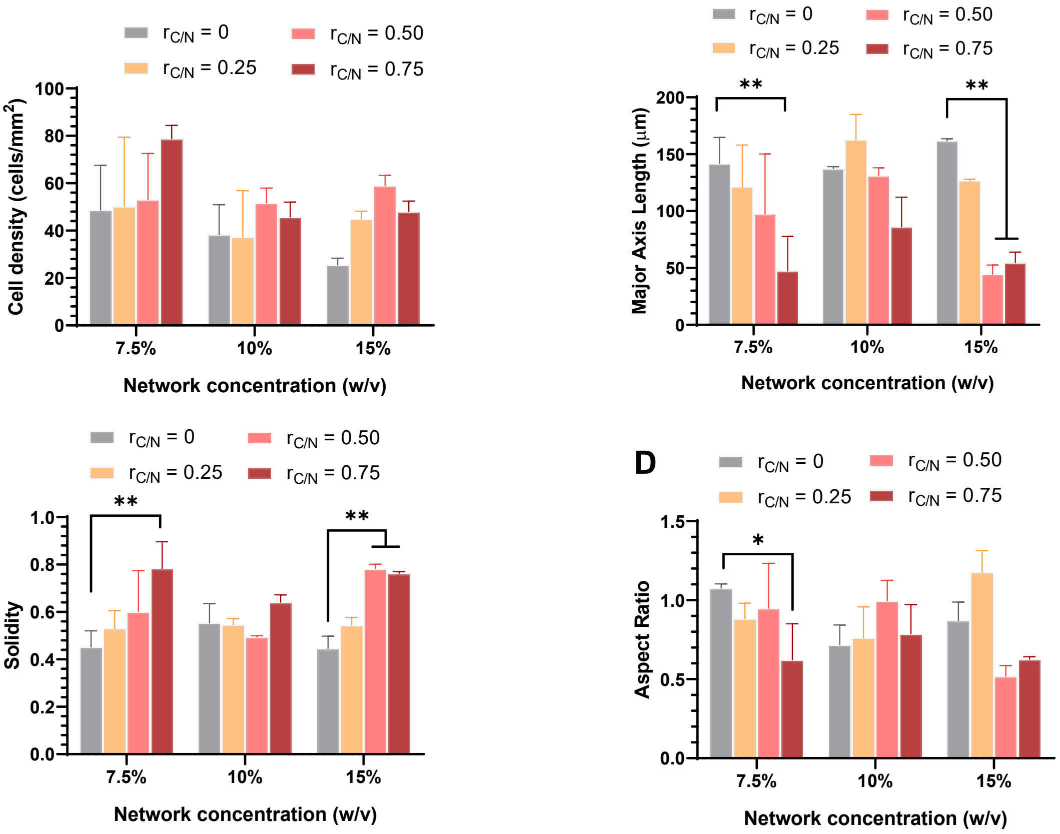


**Figure S10. Cell density and additional morphological parameters of HFF-1 fibroblasts cultured on ELR hydrogels**. (A–D) Cell density (cells/mm$^2$) (A), major axis length (B), solidity (C) and aspect ratio (D) of HFF-1 cells cultured for 24 h at 37 °C on hydrogels prepared at initial N-ELR concentrations of 7.5, 10 and 15% (w/v), with C-ELR-to-N-ELR mass ratios, $r_{C/N}$, of 0, 0.25, 0.50 and 0.75. Individual points represent hydrogel-level means ($N = 2$). Bars represent mean ± standard deviation. Morphological parameters were analyzed using two-way ANOVA followed by Tukey’s multiple comparisons test. Brackets indicate the comparisons shown. $* p < 0.05$, $** p < 0.01$.

Additional morphological parameters showed changes (Figure S10). For all parameters, values were calculated for each hydrogel and compared at the hydrogel level. Cell density was calculated by dividing the number of nuclei identified in each image by the corresponding field area. Each full image comprised 1024 × 1024 pixels and covered 290.91 × 290.91 µm (0.08463 $mm^2$); densities were expressed as cells/$mm^2$. Several C-ELR-containing formulations showed numerically higher mean cell densities than the corresponding C-ELR-free controls, with a general tendency to increase with C-ELR loading and without significant differences between formulations. Major axis length was shorter in formulations with higher C-ELR loadings, with significant differences at all three N-ELR concentrations. Solidity increased in selected C-ELR containing formulations, particularly at $r_{\mathrm{C/N}}$ of 0.75 in the 7.5% (w/v) network and at $r_{\mathrm{C/N}}$ of 0.50–0.75 in the 15% (w/v) network, with no significant differences at 10% (w/v). Differences in aspect ratio were limited to the 15% (w/v) network. Together, these parameters complement the area and circularity results. Cell density did not differ significantly between formulations, although it tended to increase with C-ELR loading.

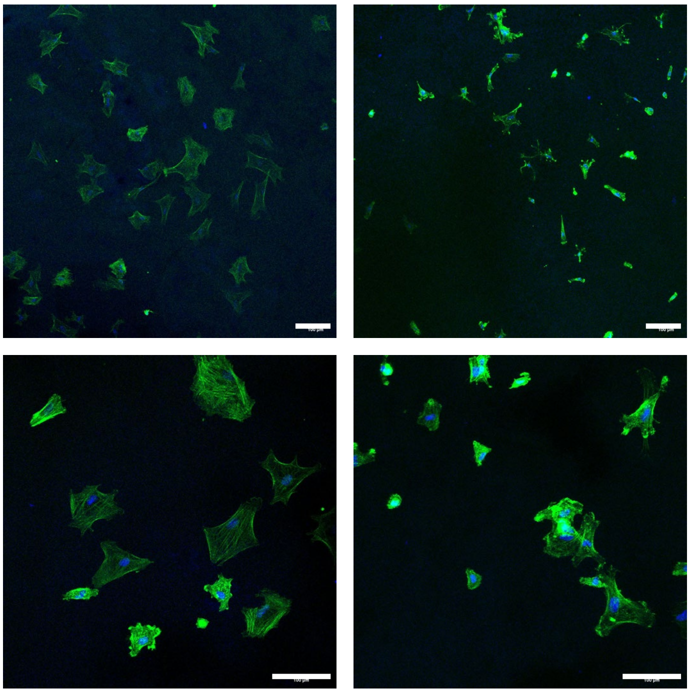


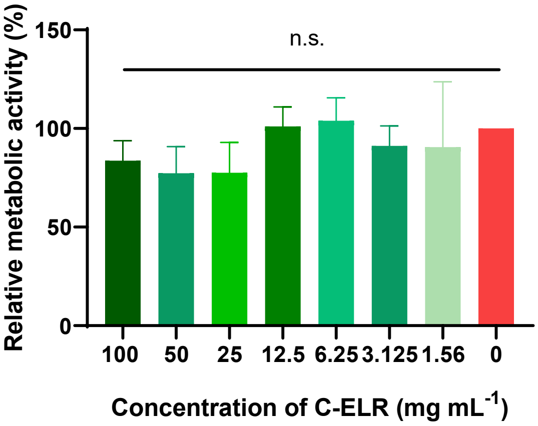


**Figure S11. C-ELR cytocompatibility and early fibroblast adhesion.**

(A) Representative fluorescence images of human foreskin fibroblasts (HFF-1) after 4 h of culture at 37 °C on hydrogels prepared at an initial N-ELR concentration of 7.5% (w/v), without C-ELR (−C-ELR) or with C-ELR at a $r_{C/N}$ of 0.50 (+C-ELR). F-actin is labeled with phalloidin–iFluor 488 (green), and nuclei are stained with DAPI (blue). Upper and lower rows show images acquired using 10× and 20× objectives, respectively. Scale bars: 100 µm.

(B) Relative metabolic activity of HFF-1 cells following 24 h of exposure to C-ELR at concentrations ranging from 1.56 to 100 mg $mL^{-1}$, assessed using the Alamar Blue assay and expressed as a percentage of the untreated control ($0$ mg $mL^{-1}$). Bars represent mean ± standard deviation of three replicates. Statistical comparisons were performed using one-way ANOVA followed by Dunnett’s multiple-comparisons test, comparing each C-ELR concentration with the untreated control. No significant differences were detected; n.s., not significant ($p > 0.05$).

After 4 h of culture, attached fibroblasts with signs of spreading were observed on both C-ELR-free hydrogels and the formulation containing C-ELR at $r_{C/N}$ of 0.50 (**Figure S11A**). These images show that C-ELR incorporation permits initial attachment and the onset of spreading in the formulation examined. Exposure to C-ELR for 24 h did not produce significant differences in metabolic activity relative to the untreated control across the concentration range of 1.56–100 mg $mL^{-1}$ (**Figure S11B**). Together, these controls provide no evidence of overt acute cytotoxicity under the conditions tested.
